# The splicing dysregulation by WX-02-23 inhibits proliferation and leads to dose-dependent apoptosis in MDA-MB-231

**DOI:** 10.64898/2026.12.19.775497

**Authors:** Daniel Park, Diana Athonvarangkul

## Abstract

Breast cancer is one of the most commonly diagnosed cancers in women. Triple negative breast cancer (TNBC), defined by the absence of estrogen receptor alpha (ERα), progesterone receptor (PR) negative, and human epidermal growth factor receptor 2 (HER2), is aggressive subtype with a poor prognosis. Despite significant therapeutic advances, TNBC remains challenging to treat. The synthetic small molecule WX-02-23 was recently shown to modulate the chromatin binding activity of FOXA1, inhibit cell proliferation and inducing apoptosis in prostate cancer. WX-02-23 also inhibits the spliceosome protein SF3B1. Here, we investigated the effect WX-02-23 on TNBC cell line MDA-MB-231 cell line, which expresses low level of FOXA, to evaluate its potential as an anti-cancer agent. WX-02-23 inhibited cell proliferation in low dose and induced apoptosis in high doses. RNA-seq analysis revealed widespread alterations in splicing that likely underlie the cellular effect of WX-02-23. Mis-spliced transcripts included genes involved in DNA replication and cell-cycle regulation, while high-dose treatment markedly increased expression of stress-associated genes. Overall, our findings indicate that disruption of RNA splicing is a major mechanism underlying the effects of WX-02-23 in MDA-MB-231 cells.

## Introduction

Triple negative breast cancer (TNBC), which lacks the expression of ER alpha, PR, and HER2, accounts for 15-20% of all breast cancers cases and represents one of the most aggressive breast cancer types. Although chemotherapy is an established treatment for TNBC, its clinical efficacy remains limited [1]. The progression of TNBC is regulated by multiple signaling pathways including PI3K/AKT, TGFβ, Hedgehog, WNT, and mTOR [2,3].

Recently, the synthetic tryptoline acrylamide WX-02-23 was developed and shown to have anti-cancer activity in prostate cancer [4]. WX-02-23 inhibits both FOXA1 and the spliceosome protein SF3B1 [4,5]. In prostate cancer cells, WX-02-23 remodels chromatin structure by inhibiting FOXA1 binding site and causing apoptosis [5]. In T cells, WX-02-23 inhibits SF3B1 and alters the generation of Interleukin-2-inducible T-cell kinase (ITK) [6]. These findings indicate that the biological effects of WX-02-23 may vary according to the cellular context, including the expression of FOXA1.

Pre-mRNA splicing is essential for gene regulation and is increasingly recognized as a therapeutically vulnerable process in cancer [7,8]. SF3B1 is a core component of the U2 small nuclear ribonucleoprotein (snRNP) complex and regulates branchpoint recognition and 3’ splice-site selection [9,10]. WX-02-23 has been identified as a covalent ligand of SF3B1 that disrupts spliceosome function [4,11].

In this study, we investigated the effect of WX-02-23 in the MDA-MB-231 TNBC cell line, which expresses little to no FOXA1 [8]. We treated MDA-MB-231 with increasing concentrations of WX-02-23 and assessed cell proliferation and apoptosis over three days. WX-02-23 produced distinct, dose-dependent effects. At 1 µM, WX-02-23 induced abnormal alternative-splicing associated with suppression of DNA replication and cell cycle. At higher concentrations (5 µM and 10 µM) of WX-02-23, MDA-MB-231 displayed a severe stress state accompanied by apoptosis. In conclusion, our data established a WX-02-23-induced splicing disruption in MDA-MB-231.

## Materials and Methods

### Cell Culture and WX-02-23 treatment

MDA-MB-231 (HTB-26, ATCC) cells were cultured at 37 °C with 5% CO_2_ in DMEN with 10% fetal bovine serum (FBS), 100 µg/mL streptomycin, 100 U/mL penicillin (Cat# 15140-122, Life Technologies) and Glutamax (Cat# 35050, Life Technologies). Cells were passaged upon reaching 80-90 % confluency by using trypsin (#25200056, Gibco). Cells were treated with vehicle control (DMSO) or 1, 5, or 10 µM of WX-02-23 (#10-3969, Focus Biomolecules). Cells were collected after 1, 2, or 3 days after treatment. Three biological replicates were performed and analyzed per treatment and time point.

### MTT Assay

MTT assay was performed as previously published [12]. In short, MTT ((3-(4,5-Dimethylthiazol-2-yl)-2,5-Diphenyltetrazolium Bromide))(#M2003, Sigma) was dissolved in sterile phosphate-buffered saline (PBS) at a concentration of 5 mg/mL, filter-sterilized, and stored at – 20 °C until use. MDA-MB-231 cells were seeded into 96 well plate at a concentration of 1X10^4^ cells/well. 24 hours after plating, cells were treated with WX-02-23. At 24, 48, and 72 hours after treatment, MTT assay was performed. 10 µL of MTT solution was added and incubated for 1.5 hours at 37 C. The MTT solution was then removed, and 130 µL of dimethyl sulfoxide (DMSO) was added to each well to dissolve the formazan crystals. Absorbance was measured at 540 nm.

### EdU Incorporation

DNA Incorporation assay to measure DNA synthesis was performed according to the manufacturer’s instruction (Click-iT EdU Cell Proliferation Kit, #C10338, Invitrogen). In brief, 10 µL of EdU solution was added to MDA-MB-231 in culture medium and incubated for 1 hour. Cells were washed three times with DMEM, added new 10% FBS/DMEM medium, and incubated for 24 hours. Cells were fixed with 3.7% formaldehyde in PBS, followed by manufacturer’s instruction. EdU-positive nuclei and DAPI positive total nuclei were quantified from five independent fields per biological replicate. The proportion of EdU-positive nuclei relative to the total nuclei was calculated.

### Cleaved-caspase-3 immunostaining

MDA-MB-231 cells treated with WX-02-23 were fixed in 3.7% formaldehyde at room temperature for 15 min and washed three times with PBS. Fixed cells were permeabilized with 0.3% Triton X-100 in PBS for 15 min, washed with PBS three times, followed by blocking with 3% bovine serum albumin (BSA) for 30 min at room temperature. Samples were then incubated overnight at 4°C with cleaved-Caspase 3 (c-Casp3)(Cell Signaling, Cat# 9661S) diluted in 3% BSA. After three 10-min washes with PBS, the secondary antibody (Invitrogen, A31572) diluted 1:500 in 3% BSA were applied for 30 min at room temperature. Following three additional 15-min PBS washes, nuclei were counterstained with DAPI for 10 min. c-Casp 3-positive cells were quantified from five fields per biological replicate. The proportion of c-Casp3 relative to the total nuclei were calculated.

### Reverse Transcription and Quantitative PCR (RT-qPCR)

Total RNA was isolated from MDA-MB-231 using the RNeasy Mini Kit according to the manufacturer’s instructions. 1 μg of total RNA was reverse-transcribed for cDNA synthesis, by using ReverTra Ace™ qPCR RT Master Mix (TOYOBO, FSQ-201). Quantitative real-time PCR (qRT-PCR) was performed by using iTaq Universal SYBR Green Supermix with a CFX384 Real-Time PCR Detection System. The amplification protocol comprises of an initial denaturation step at 95°C for 15 min, 40 cycles of denaturation at 94°C for 10 s, and annealing/extension at 60°C for 45 s. The primer sequences for this study include, p27 (CDKN1B) forward, 5′-TCTGAGGACACGCATTTGGT-3′ and reverse, 5′-GGGAACCGTCTGAAACATTT -3′; TERT forward, 5′-TGTGCACCAACATCTACAAG -3′ and reverse, 5′-GCGTTCTTGGCTTTCAGGAT -3′; FYN forward, 5′-AAGATGCTGAGCGACAGCTA -3′ and reverse, 5′-GAATAGGCACCTTTGGTGGT -3′, and β-actin forward, 5′-GACAGGATGCAGAAGGAGA-3′ and reverse, 5′-CCACATCTGCTGGAAGGTGG -3′.

### Bulk RNA-seq and data analysis

Total RNA was isolated from MDA-MB-231 using the RNeasy Mini Kit (Qiagen, 74106) according to the manufacturer’s instructions. RNA quality and integrity were assessed with the Agilent 2100 Bioanalyzer (Agilent Technologies). Sequencing libraries were prepared using the Total RNA Prep with Ribo-Zero Plus (Illumina) following the manufacturer’s protocol, and applied to the Illumina NovaSeq X Plus. Raw paired-end sequencing reads were preprocessed using fastp (v0.23.4) with default settings, and read quality was evaluated using FastQC (v0.12.1) [13]. Clean reads were aligned to the human reference genome (GRCh38) using STAR (v2.7.11b) [14], and the resulting BAM files were sorted and indexed with samtools (v1.21). Gene expression levels were quantified in alignment-based mode using Salmon (v1.10.3) with either a GFFread-generated transcript reference or a transcript FASTA reference specified by the *-t* option [15]. The resulting expression matrices were used for downstream analyses. Differential gene expression analysis was performed using DESeq2 (v1.38.3) [16], with differentially expressed genes defined as those with a false discovery rate (FDR) < 0.01 and an absolute log_2_ fold change > 1. Genes were ranked using the DESeq2 Wald statistic. Gene set enrichment analysis (GSEA) was performed by using fgsea against MSigDB Hallmark, and Gene Ontology Biological Process gene sets. GENCODE v48 annotations were used throughout the expression and splicing analyses. Alternative splicing was analyzed using rMATS v4.3.0 from STAR-aligned genomic BAM files [17]. Analyses were performed using paired-end, unstranded settings, a nominal read length of 151 nucleotides, and the variable-read-length option.

### Statistics

Statistical analyses were performed using paired or unpaired two-tailed Student’s *t*-tests, as appropriate. Data are presented as the mean ± SEM. Detailed information regarding the statistical analyses, including sample sizes, biological replicates, and statistical tests used for each experiment, is provided in the corresponding figure legends.

## Results

### WX-02-23 inhibits the proliferation and induces apoptosis in MDA-MB-231 cells

We treated MDA-MB-231 with differing concentrations of WX-02-23 to examine its effects on cell growth. Treatment with 1 µM of WX-02-23 inhibited cell growth (Figure 1A), whereas 5 µM and 10 µM of WX-02-23 treatment resulted in a marked decrease in the number of attached cells. Consistent with these observations, MTT assay demonstrated a concentration and time-dependent decrease in metabolic activity following WX-02-23 (Figure 1B). These findings indicate that WX-02-23 inhibits MDA-MB-231 cell growth and exerts cytotoxic effects in higher concentrations.

**Figure 1.**
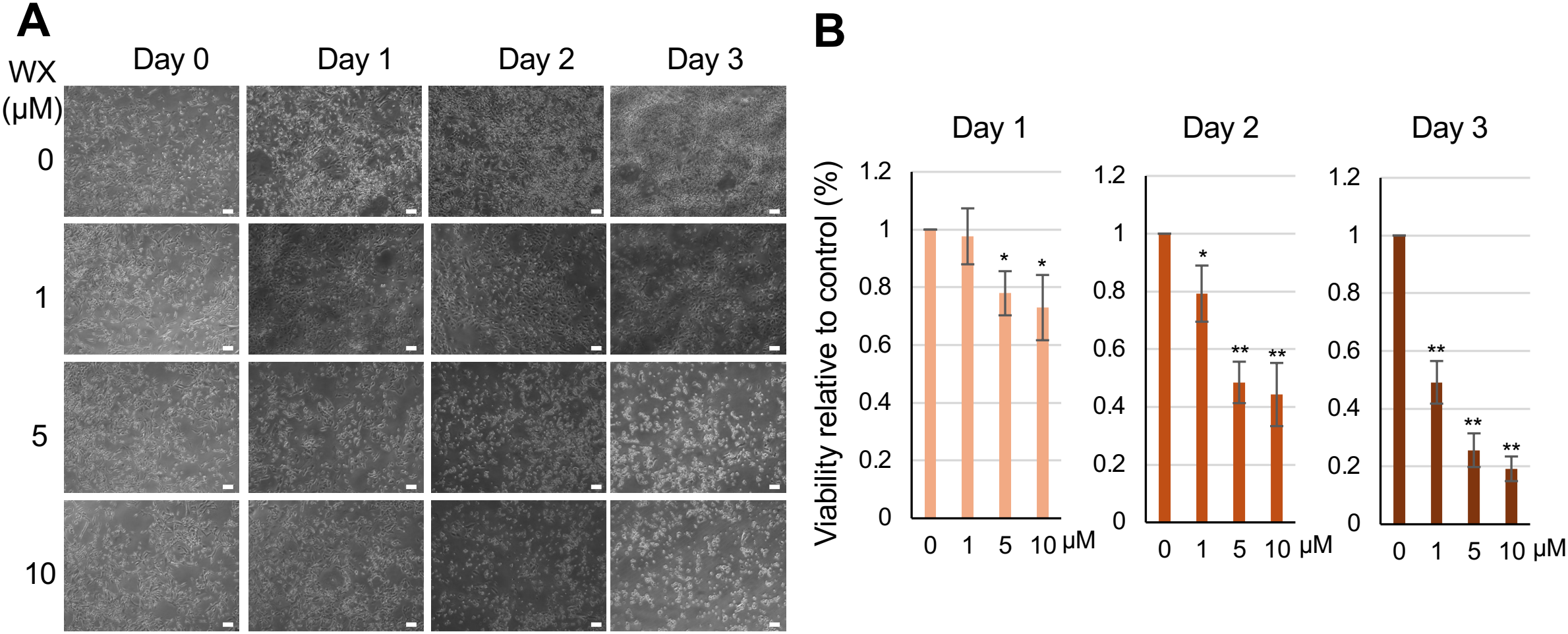
WX-02-23 (WX) is anti-proliferative and cytotoxic to MDA-MB-231 in dose-dependent manner. (A) MDA-MB-231 cells stopped growing at 1 µM of WX-02-23 treatment. At 5 µM and 10 µM WX-02-23 treatment, MDA-MB-231 cells detached from plate and died. WX = WX-02-23. Scale bars: 100 µm. (B) Viability of MDA-MB-231 cells were measured by using MTT assay. Relative viability at 1, 5, 10 µM WX-02-23 treated cells are shown against untreated cells. Error bars represent SEM. *p < 0.01, and **p < 0.001

To further assess the effects of WX-02-23 on cell proliferation, we performed an EdU incorporation assay [18]. Treatment with 1 µM WX-02-23 significantly reduced EdU incorporation, while EdU-positive cells were rarely detected following treatment with 5 µM and 10 µM WX-02-23 (Figure 2A). These results further support the anti-proliferative effect on MDA-MD-231. We next assessed apoptosis by immunostaining for cleaved caspase 3 (c-Casp3) [19]. Few c-Casp3-positive cells were detected following treatment with 1 µM WX-02-23, whereas substantially more c-Casp3-positive cells were observed at 5 and 10 µM (Figure 2B), indicating that higher concentrations of WX-02-23 induce apoptosis.

**Figure 2.**
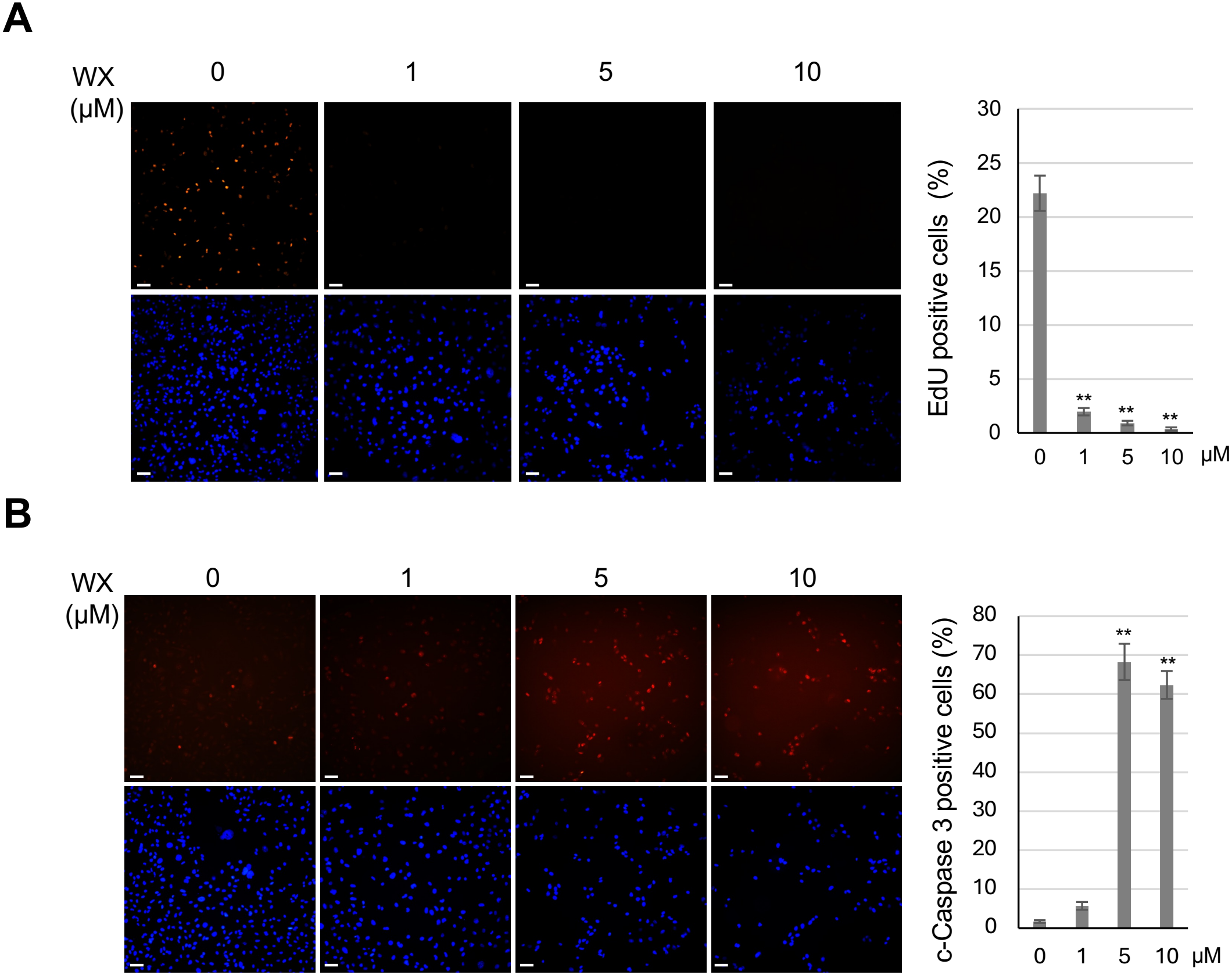
Suppression of cell proliferation and increase of apoptosis in MDA-MB-231 treated with WX-02-23. (A) While the around 23% of non-treated MDA-MB-231 incorporate EdU for 1 hour, WX-02-23 treatment dramatically reduce the EdU incorporation in 1, 5, and 10 µM. (B) High dose of WX-02-23 (5, and 10 µM) treatment induces the increase of cleaved caspase 3 (c-Caspase3) positive cells in MDA-MB-231. WX = WX-02-23. Scale bars: 100 µm. Error bars represent SEM. **p < 0.01.

To investigate potential molecular mechanisms underlying the effects of WX-02-23 inhibit the MDA-MB-231, we performed RT-qPCR to quantify the expression of *FYN*, *p27* (p27KIP1, or CDKN1B), and *TERT* (Supplementary Figure 1). *FYN* promotes tumor growth and proliferation [20]. WX-02-23 treatment reduced *FYN* expression, consistent with its inhibitory effects on MDA-MB-231 cell growth (Supplementary Figure 1A). Conversely, expression of the cell-cycle inhibitor CDKN1B (*p27)* [21] increased progressively over the three day treatments (Supplementary Figure 1B). *TERT*, which promotes cancer cell proliferation [22] was markedly reduced following WX-02-23 treatment (Supplementary Figure 1C). Together, these findings indicated that 1 µM WX-02-23 primarily suppresses cell proliferation in MDB-MB-231, whereas higher concentrations (5 µM and 10 µM) additionally induce apoptosis.

### WX-02-23 exposure is accompanied by broad transcriptional alterations

To investigate the molecular mechanisms underlying the anti-proliferative and apoptotic effects of WX-02-23 in MDA-MB-231 cells, we performed RNA-sequencing. Global transcriptome analysis showed distinct gene expression patterns between cells treated with 1 µM and those treated with 5 or 10 µM WX-02-23 (Supplementary Figure 2A). Principal component analysis (PCA) demonstrated clear separation of samples according to WX-02-23 concentration, indicating that dose is a major factor in transcription variation (Supplementary Figure 2B). Samples also separated by treatment duration, especially with 1, 5, and 10 µM treatment groups.

Differential gene expression analysis showed reduced expression of genes involved in DNA replication and cell cycle regulation following treatment with 1 µM WX-02-23 (Figure 3A). Consistent with these findings, gene set enrichment analysis (GSEA) demonstrated significant enrichment of cell cycle and DNA synthesis genes among the downregulated transcripts (Figure 3B). Hallmark pathway analysis further showed positive enrichment of unfolded protein response (UPR), TFN*α* signaling, and p53 pathway genes following 1 µM WX-02-23 treatment compared to vehicle control. In contrast, genes associated with the mitotic spindle, G2/M checkpoint, and E2F target genes were progressively suppressed from day 1 to day 3 of treatment (Figure 3C). Together, these findings suggest that low dose WX-02-23 suppresses MDA-MB-231 cell proliferation by inhibiting transcriptional programs involved in DNA replication and cell-cycle progression while activating cellular stress-response pathways.

**Figure 3.**
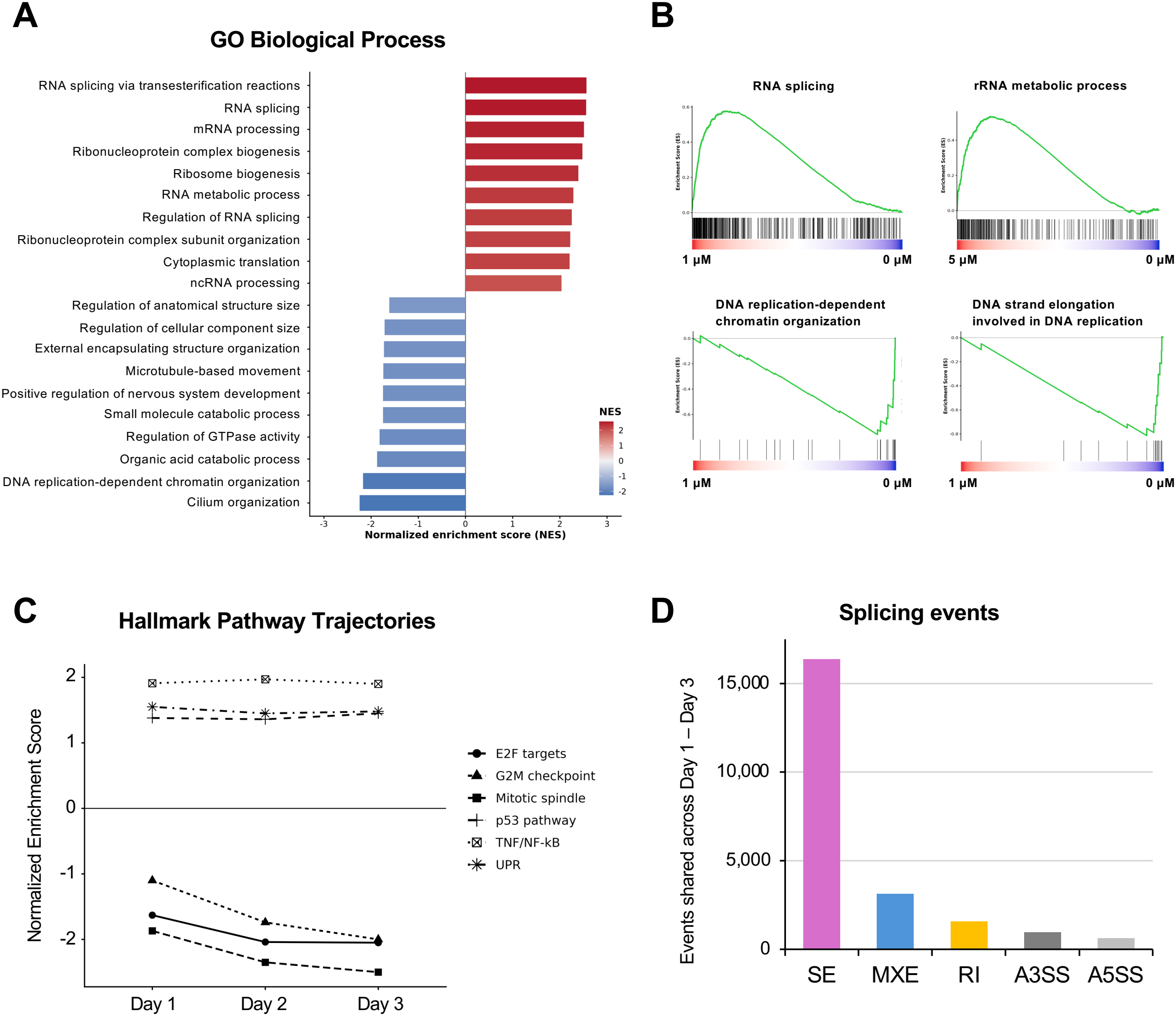
Dysregulation of RNA splicing is a major molecular program affected by WX-02-23 treatment. (A) Gene Ontology (GO) analysis at day 1 in MDA-MB-231 cells treated with 1 µM WX-02-23 shows the enrichment of RNA splicing and RNA metabolism related processes, and the suppression of cilia related process, DNA replication process, and cell structure related processes. (B) Gene Set Enrichment Analysis (GSEA) shows the enrichment of RNA splicing and rRNA metabolic process, and depletion of DNA replication-dependent chromatin organization and DNA strand elongation. (C) Hallmark Pathway analysis shows that TNF*α* pathway, unfolded protein response (UPR) pathway and p53 pathway are highly expressed over 3 day treatment, while E2F targets, G2M checkpoint, and mitotic spindle related pathways are suppressed. (D) A number of mis-regulation of splicing events were found throughout 3 day treatment. SE (Skipped Exon), MXE (Mutually Exclusive Exon), RI (Retained Intron), A3SS (Alternative 3’ Splice Site), and A5SS (Alternate 5’ Splice Site).

### WX-02-23 exhibits dysregulation in splicing

Because MDA-MB-231 express little to no FOXA1, SF3B1 is a likely target of WX-02-23, SF3B1 is a core component of the spliceosome that regulates pre-mRNA splicing by participating in branchpoint recognition and 3’ splice-site selection [8]. To examine the molecular effects of WX-02-23 on RNA splicing, we analyzed alternative splicing events following treatment with 1 µM WX-02-23 (Figure 3D). Across day 1 – 3, we identified 22,652 differential splicing events. Skipped exon (SE, 16,378 events) was the predominant event, followed by mutually exclusive exon (MXE, 3,117 events), retained intron (RI, 1,583 events), A3SS (953 events) and A5SS (621 events) (Figure 3D). These recurrent splicing events occurred across 6,123 unique genes, indicating widespread disruption of RNA processing rather than isolated splice-site abnormalities (Supplementary Figure 3A). Most affected genes contained a limited number of recurrent splicing events, with a mean of 3.7 and a median of 2 events per gene (Supplementary Figure 3A). Consistent with the differential gene expression analysis, recurrently mis-spliced genes included regulators for DNA replication and cell cycle progression, including *TFBP1, ORC2, CDC6, CKD2, CCNE1* and *TOP2A* (Supplementary Figure 3BC). These findings indicate that WX-02-23 broadly disrupts RNA splicing in MDA-MB-231 cells, including transcripts involved in replication licensing, E2F activity, and mitotic progression.

### Higher concentration of WX-02-23 produces a major transcription transition to apoptosis

Because extensive cell death was observed following treatment with 5 µM and 10 µM WX-02-23 treatment on day 2 and 3, mechanistic analyses of high-dose treatment focused on day 1 before substantial loss of viable cells occurred. Compared with 1 µM treatment, 8,481 genes were significantly altered at both 5 µM and 10 µM, including 4,238 genes uniquely altered at the higher concentrations (Supplementary Figure 4A). Thus, these findings indicate that high-dose WX-02-23 induces a major transcriptional transition beyond the cytostatic effects observed at 1 µM.

Gene Ontology (GO) biological process analysis revealed distinct transcriptional changes with both 5 and 10 µM WX-02-23 relative to 1 µM (Figure 4A). At 5 µM, positively enriched processes included complement activation, inflammatory responses, ion transport, and microtubule-associated functions, while processes involved in DNA replication, mitotic nuclear division, G2/M transition, and cytokinesis were suppressed. Similarly, 10 µM treatment increased inflammatory, cytokine, humoral immune, and cilium-associated processes while suppressing DNA replication, mitotic spindle organization, chromosome segregation, and cell-cycle checkpoint pathways. GSEA further identified enrichment of axoneme assembly, RNA surveillance, and chromatin segregation gene sets following high dose treatment (Figure 4B).

**Figure 4.**
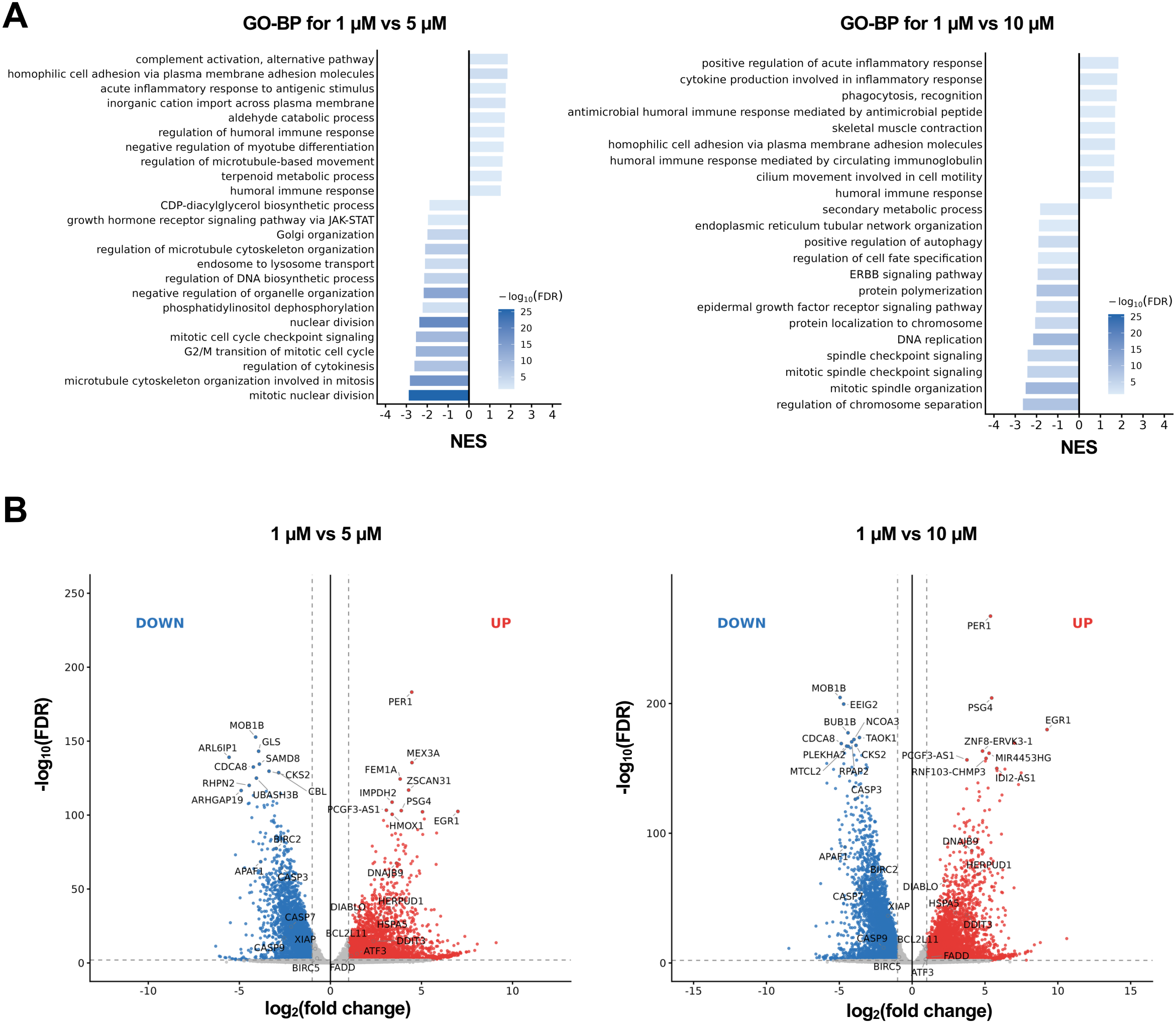
Stress-related pathways are major pathways induced in MDA-MB-231 cells treated with high dose WX-02-23. (A) Gene Ontology-Biological Processes analysis to compare 1 µM treatment condition to 5 or 10 µM treatment conditions show the enrichment of stress-related and inflammatory regulatory processes, and suppression of cell cycle and replication related processes. (B) Volcano plots show the example genes in the pathways that are up- or down-regulated in 5 and 10 µM compared to 1 µM WX-02-23 treated MDA-MB-231 cells.

Focused analysis of stress and apoptosisrelated genes showed strong induction of unfolded protein response (UPR) and stress-response genes, including *DNAJB9, HERPUD1, HSPA5,* and *DDIT3* (Supplementary Figure 4B). Volcano plots further demonstrated extensive dose-dependent transcriptional remodeling at both 5 and 10 µM treatment relative to 1 µM treatment, with broad changes in gene expression. High-dose treatment prominently increased expression of stress-associated genes, including *PER1*, and *ATF3*, while reducing expression of genes involved in cell survival and apoptosis regulation including *XIAP, BIRC5*, and *APAF1* (Figure 4B). Overall, these findings demonstrate that high doses of WX-02-23 induces a pronounced transcriptional shift characterized by cellular stress and inflammatory response, coupled with suppression of proliferative and survival programs, consistent with induction of apoptosis observed at higher drug concentrations.

## Discussion

In this study, we examined the response of MDA-MB-231 breast cancer cells to WX-02-23 in dose-dependent manner. We found that WX-02-23 induced the anti-proliferative effect at 1 µM concentration, whereas higher concentrations (5 µM and 10 µM) induced apoptosis associated with a cellular stress response. We demonstrated that disruption of SF3B1-mediated splicing is a major molecular pathway underlying the WX-02-23 effect.

At 1 µM, WX-02-23 produced a strong anti-proliferative phenotype characterized by decreased in expression of genes associated with DNA replication and cell cycle progression. The extent of disrupted splicing in these genes was striking. The predominant exon-skipping events observed in WX-02-23 treated cells are consistent with the previous studies demonstrating spliceosome disruption by WX-02-23, which covalently binds to SF3B1 [4,11]. Our detailed analysis of alternative 3’ splice-site (A3SS) events provides additional evidence that the observed change in splicing involves the disruption of branchpoint and 3’ splice-site recognition [9]. Because FOXA1 expression is low in MDA-MB-231 cells, the present study primarily focused on the analysis of the SF3B1-associated splicing events. However, not all biological effects can necessarily be attributed to SF3B1 inhibition. Future studies examining direct target engagement of WX-02-23 with SF3B1, and potentially FOXA1, will help establish a definitive causal relationship between WX-02-23 and its molecular targets in MDA-MB-231 cells.

At higher concentrations of WX-02-23, apoptosis in MDA-MB-231 cells appear to result from profound cellular stress and loss of proliferative capacity. Increased expression of UPR genes, together with decreased expression of anti-apoptotic genes, may create a cellular state permissive to caspase-mediated apoptosis [23]. An important limitation of the high-dosage analyses at later time points, particularly day 2 and day 3, was that RNA-seq analysis was biased toward cells that remained attached to the culture plate, whereas dead or detached cells were not captured. Consequently, our mechanistic analysis focused primarily on day 1 high-dose response, when transcriptional changes could be assessed before extensive cell loss. Data from days 2 and 3 were used primarily for phenotypic confirmation of the apoptotic response.

In conclusion, our data demonstrate that WX-02-23 disrupts pre-mRNA splicing in MDB-MB-231 cells, leading to proliferation arrest, and at higher concentrations, a severe cellular stress response and apoptosis. These findings provide mechanistic insight in how pharmacological disruption of splicing by WX-02-23 can produce anti-cancer effects.

## CRediT authorship contribution statement

Daniel Park: Conceptualization, Investigation, Writing - original draft, Writing - review & editing. Diana Athonvarangkul: Conceptualization, Methodology, Investigation, Writing - review & editing.

## Data Availability

The bulk RNA-sequencing data has been deposited to the NCBI Gene Expression Omnibus (GEO) under accession number GSE347539.

## Acknowledgements

We thank the Yale Genomics and Bioinformatics Core for bulk RNA sequencing.

## Appendix A. Supplementary data

The following is the Supplementary data to this article:

**Supplementary Figure 1.**
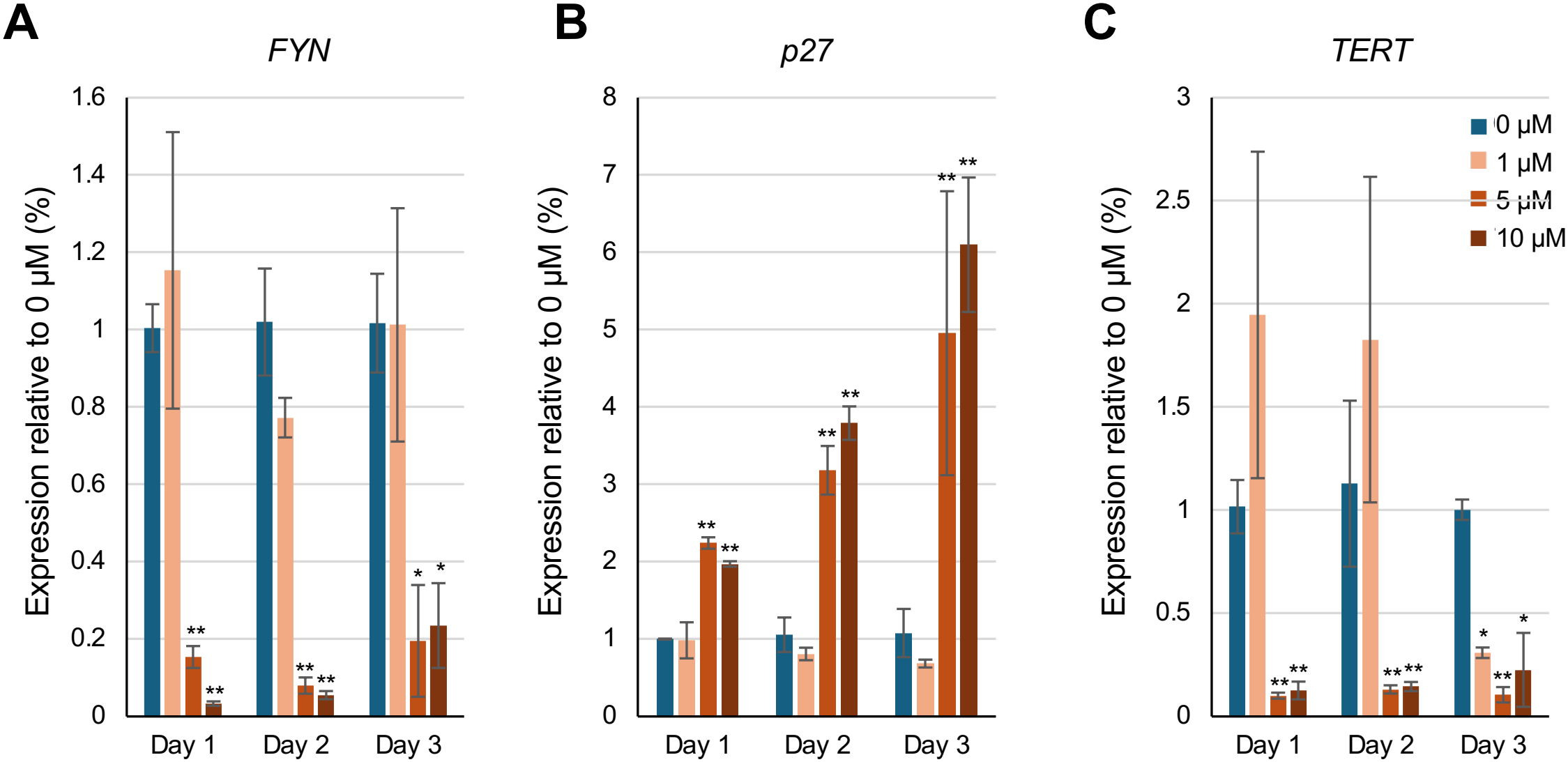
Expression of key genes for MDA-MB-231 proliferation. (A) Expression of FYN that is critical for proliferation of MDA-MB-231 is dramatically decreased in 5 µM and 10 µM WX-02-23 treatment. (B) Expression of cell cycle inhibitor p27 increased with 5 µM and 10 µM WX-02-23 treatment. (C) Expression of telomerase TERT is dramatically decreased in 5 µM and 10 µM WX-02-23 treatment.

**Supplementary Figure 2.**
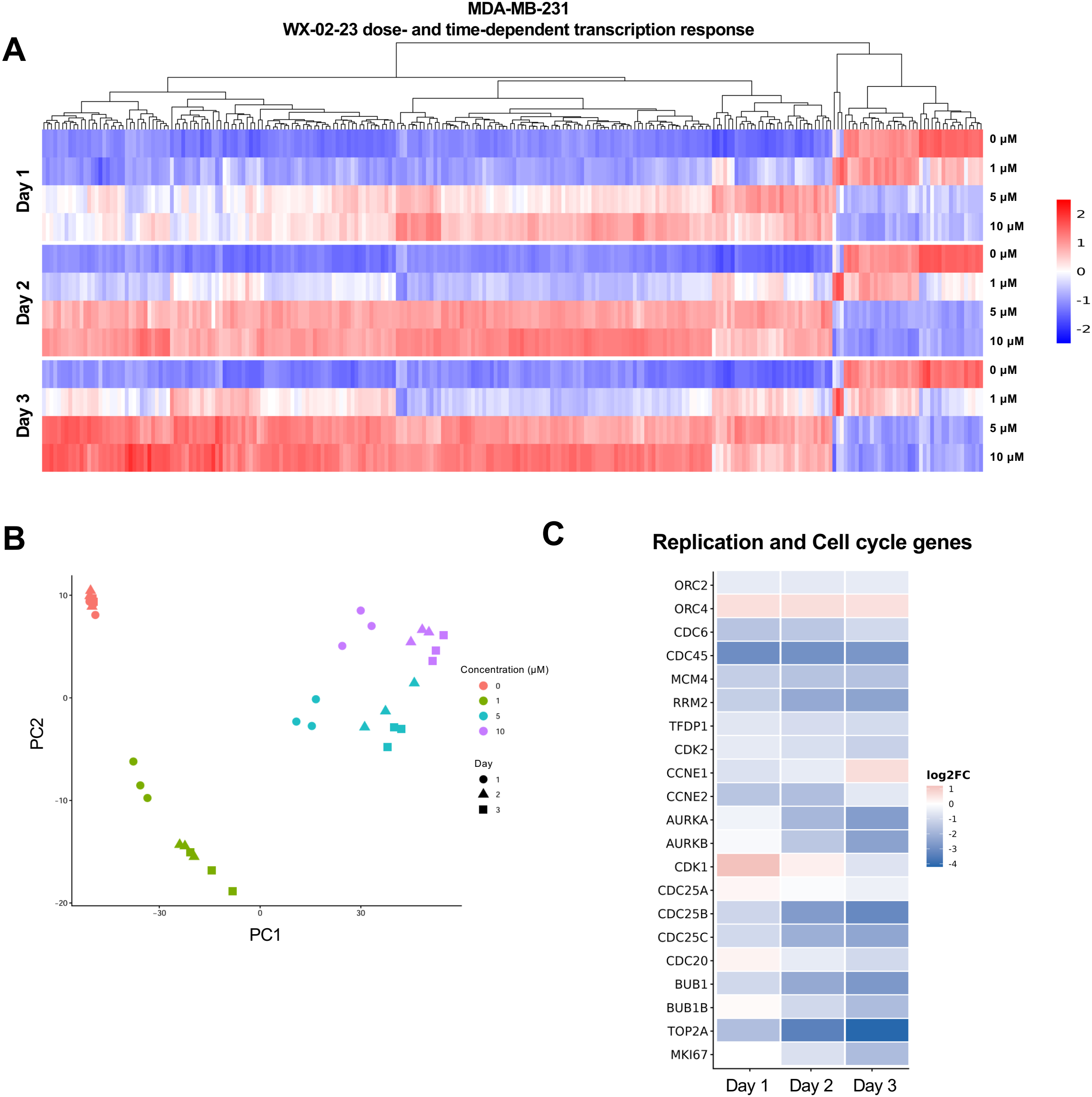
WX-02-23 induces anti-proliferative signature in MDA-MB-231 at 1 µM concentration, while at high dose it induces stress-related signals for apoptosis. (A) Transcriptome analysis shows the global gene expression at MDA-MB-231 treated at high dose (5 and 10 µM) WX-02-23 display different gene expression pattern compared to 1 µM WX-02-23 treated cells. (B) PCA analysis shows the separation of samples according to the treatment concentrations. Samples at day 2 and day 3 also showed the separation from day 1 treatment condition. (C) Replication and Cell cycle genes are enriched in 1 µM WX-02-23 treat cells throughout 3 day treatment.

**Supplementary Figure 3.**
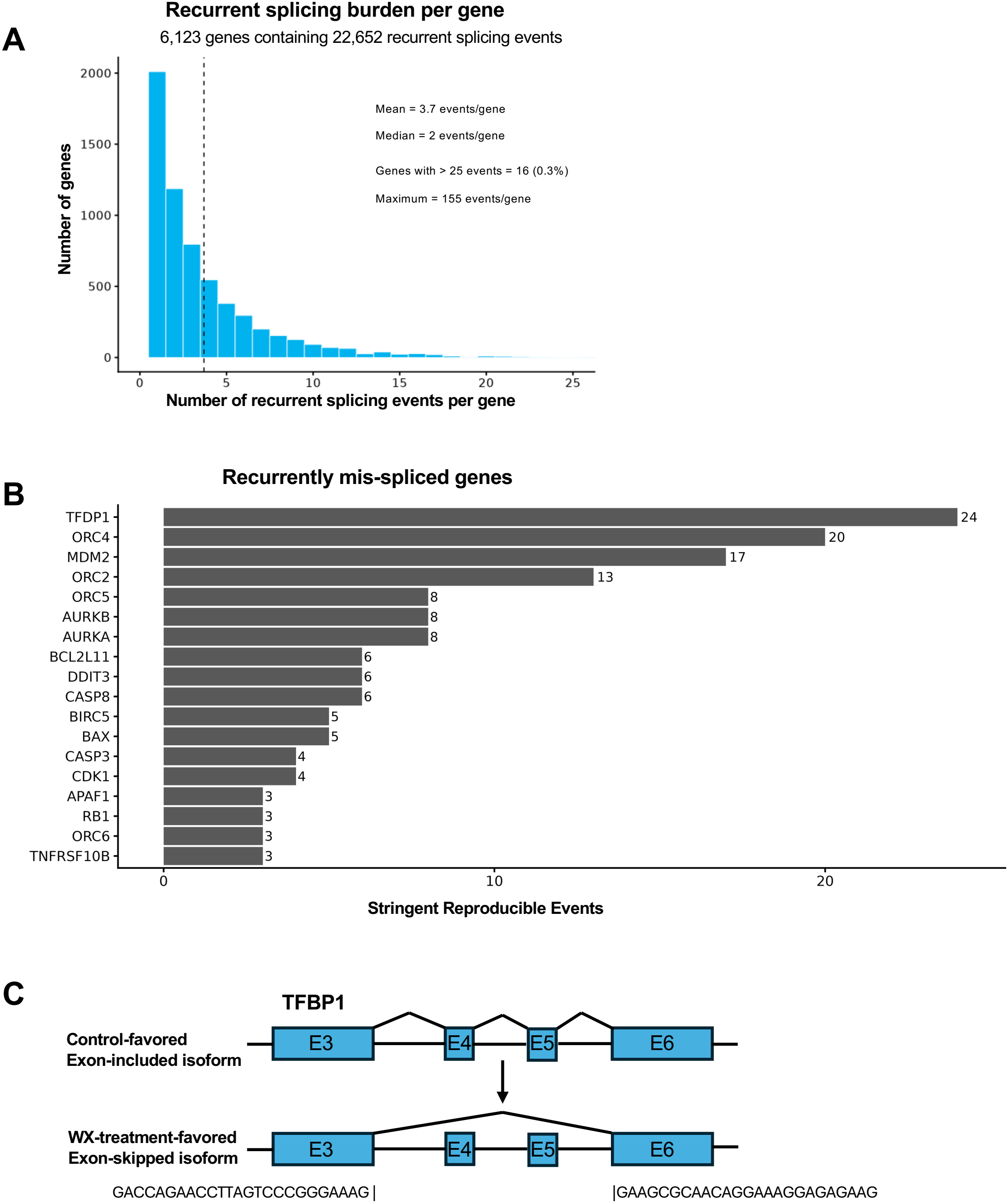
A number of DNA replication and cell cycle related genes recurrently show the mis-splicing. (A) Recurrent splicing burden per gene plot. On average, 3.7 mis-splicing events were found per gene with median 2 events per gene. 16 genes out of 6,123 genes show more than 25 events with maximal 155 events. (B) Example genes that show the recurrent mis-splicing throughout three day treatment, which includes DNA replication and cell cycle genes. (C) TFBP1 show the multiple exon skipping.

**Supplementary Figure 4.**
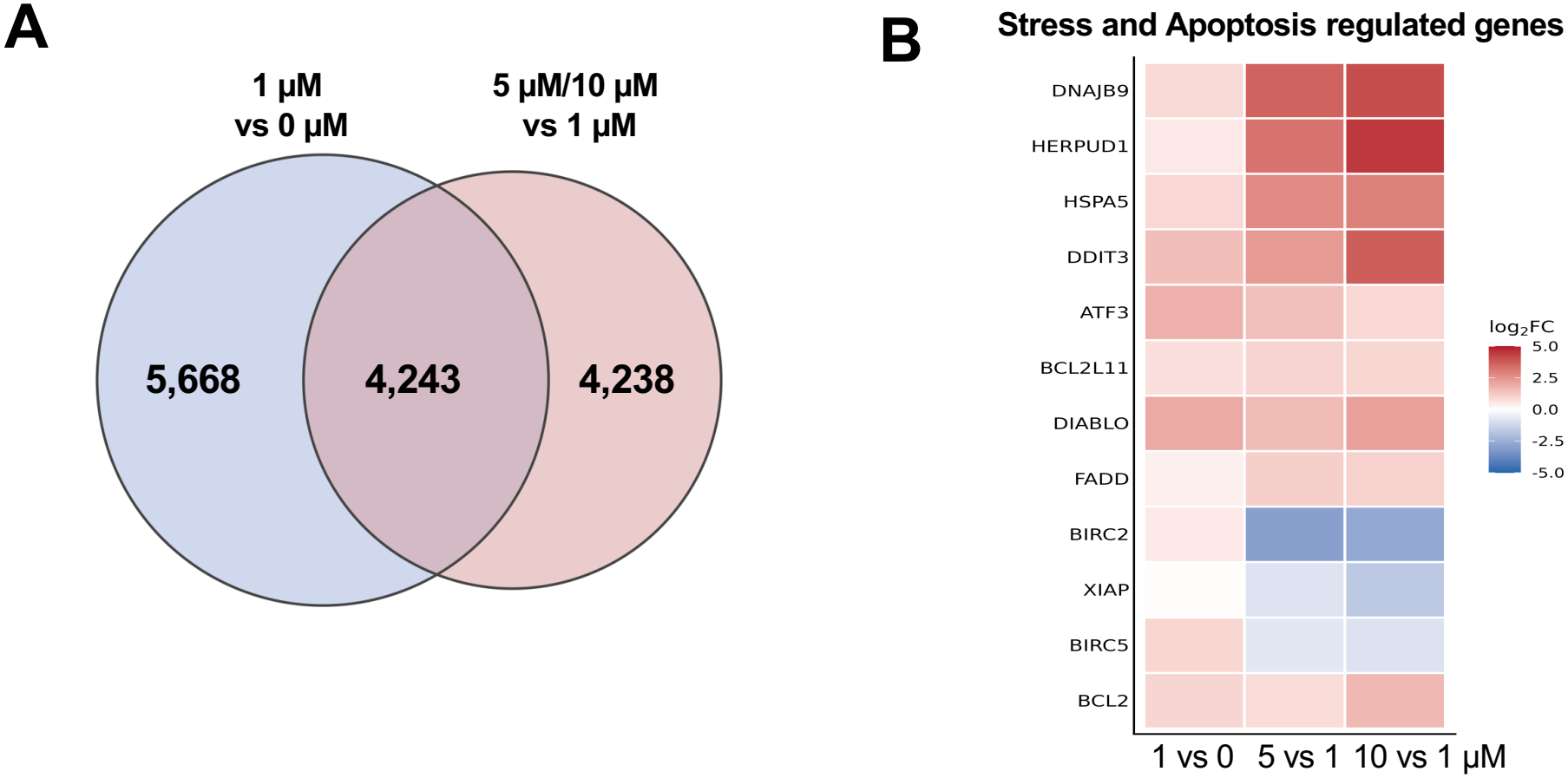
Transcriptional transition in high dose WX-02-23 treatment. (A) Venn Diagram that show the genes that are differentially in high dose (5 and 10 µM) compared to 1 µM treatment condition. 4,238 genes are uniquely expressed in high dose conditions. (B) Heatmap that show the genes up- or down-regulated in high dose conditions. Stress-related genes are upregulated, while anti-apoptotic genes are down regulated.

